# A Porcine Model Simulating Heart Transplantation without Cardiectomy

**DOI:** 10.64898/2026.12.09.772718

**Authors:** Zhi Tian, Mustapha Akhdar, Nicholas Martini, David Raj Chellappan, Nathan Hall, Kristof Williams, Georgina Agyekum, Nohely Hernandez Soto, Runze Ni, Nadezhda N. Zheleznova, Yuqian Tian, Lei Wang, Ruisheng Liu, Lucian Lozonschi

**Affiliations:** Department of Molecular Pharmacology & Physiology, Morsani College of Medicine, University of South Florida (USF), 560 Channelside Dr., Tampa, FL 33602, USA; USF Health Transplant Research Center (UTRC), 560 Channelside Dr., Tampa, FL 33602, USA; Surgery, AdventHealth Tampa, 3100 East Fletcher Avenue, Tampa, FL 33613, USA; Transplant Institute, Tampa General Hospital (TGH), 1 Tampa General Circle, Tampa, FL 33606, USA

**Author notes:** Correspondence to: Lucian Lozonschi, M.D. Cardiothoracic Surgery, Tampa General Hospital (TGH), 1 Tampa General Circle, Tampa, FL 33606, USA, Ruisheng Liu, M.D., Ph.D., Department of Molecular Pharmacology & Physiology, Morsani College of Medicine, USF Health Transplant Research Center (UTRC), 560 Channelside Dr., Tampa, FL 33602, USA.

**Keywords:** Cardiac transplant, Porcine, Cardiopulmonary bypass, Hypothermia, Organ injury

## Abstract

**Background:** Large animal models reproduce human cardiovascular physiology more closely than rodents and are valuable for research on cardiac transplantation. While orthotopic transplantation models replicate the complete surgical workflow as in patients, they are limited by technical complexities related to vascular length constraints and graft re-anastomosis. To facilitate research in heart transplantation, we developed a simplified *in situ* porcine surgical simulation model of heart transplantation.

**Methods:** Yorkshire swine (n=3) underwent endotracheal intubation, median sternotomy and full systemic heparinization to achieve an activated coagulation time (ACT) ≥ 400 seconds. Cardiopulmonary bypass (CPB) was established with a target cardiac index of 2.2 - 2.5 L/min/m^2^ and a mean arterial pressure (MAP) of 55 - 75 mmHg. Complete cardiac circulatory isolation was achieved by snaring or clamping the superior and inferior vena cava (SVC/IVC) and applying an ascending aortic cross-clamp. Antegrade cold del Nido cardioplegia (1 L) was delivered to arrest the heart. Myocardial hypothermia was maintained for 2 hours by circulating 4 °C water through a sterile topical cooling pad positioned in the pericardial cradle. The cross-clamp and caval constraints were then released, native cardiac rhythm was restored, and the animals were weaned from CPB and monitored for 4 hours. Blood, urine and blood gas samples were collected hourly. Terminal tissues (heart, kidneys, lungs, liver, pancreas, spleen and brain) were harvested for multi-omics and molecular analyses.

**Results:** All three animals were maintained on full CPB in an arrested state throughout the 2-hour preservation period. The first animal could not be separated from CPB and was excluded from post-CPB analyses. The other two were weaned with restoration of native rhythm and completed the 4-hour observation on a continuous phenylephrine infusion. Heart rate (HR) and MAP were 76 ± 13 bpm and 77 ± 13 mmHg at baseline and 89 ± 8 bpm and 70 ± 18 mmHg after CPB (mean ± SD). Arterial pH fell from 7.49 (7.49-7.50) at baseline to 7.35 (7.34-7.36) at separation from CPB as PaCO_2_ rose from 43 (41-44) to 52 (49-56) mmHg. At 4 hours pH was 7.43 (7.37-7.48) and PaCO_2_ 45 (42-47) mmHg (mean, range).

**Conclusion:** In this initial experience, the *in situ* model reproduced the principal operative stresses of the recipient operation without cardiectomy or anastomoses. With further validation, it offers a platform for heart transplantation-related research such as organ preservation, graft evaluation and surgery-related remote organ injury.

## Introduction

Heart transplantation (HTx) is the definitive surgical treatment for patients with end-stage heart failure. While long-term outcomes have improved with advances in donor selection and immunosuppression, postoperative multi-organ dysfunction syndrome (MODS) remains a frequent and life-threatening complication^1-3^. During cardiac transplantation, recipient organs are subjected to several operative stresses, including non-pulsatile perfusion on cardiopulmonary bypass (CPB), the systemic inflammatory response, hemodynamic shifts and ischemia-reperfusion injury (IRI)^3-6^. Remote organ injury after cardiac surgery involves the kidneys^3,4,7,8^, lungs^4,9^, liver^10,11^, spleen^10^, pancreas^10,12^ and brain^13,14^.

In human transplant recipients, isolating the contribution of the surgical procedure itself is difficult. Clinical outcomes are confounded by pre-existing organ dysfunction, the recipient’s underlying disease, alloimmune responses and immunosuppressive drug toxicity. To isolate non-immune surgical and preservation stresses, our team previously described an orthotopic cardiac auto-transplantation swine model^2^; however, full surgical auto-transplantation presents substantial technical hurdles: porcine great vessels (ascending aorta, pulmonary artery and venae cavae) are short, creating anastomotic tension that can cause suture line tearing or vascular kinking or require synthetic graft extensions. The prolonged cross-clamp time, blood loss and reconstructive trauma add variability that can obscure early systemic responses in remote organs.

Here we report the full protocol and our initial experience with this simplified *in situ* model, which reproduces the principal operative stresses of the recipient operation: median sternotomy, full heparinization, central CPB support, caval isolation, aortic cross-clamping, cold cardioplegic arrest, 2 hours of hypothermic myocardial preservation, reperfusion and CPB weaning, without cardiectomy or vascular transection. Prior porcine CPB studies have examined *in situ* cardioplegic arrest, including 120-minute arrest with 4-hour follow-up^15^, 2-hour arrest protocols^16^, renal injury readouts^17^ and lung reperfusion dynamics^18^. Our protocol adapts these frameworks to the heart transplant recipient operation by combining total CPB with caval isolation and a 2-hour cold arrest under a sterile topical cooling pad in place of ice slush, together with hourly biofluid sampling and terminal multi-organ tissue collection. This paper gives a step-by-step description of the surgery and reports the hemodynamic and blood gas course of the first three animals.

## Materials, Equipment, and Reagents

### Animal Care and Ethical Approval

Female American Yorkshire pigs (4 - 5 months old, 60 - 70 kg) were purchased from approved vendors to match human adult physiological dimensions. The experimental procedures were approved by the Institutional Animal Care and Use Committee (IACUC, protocol ID: IS00012931) at the University of South Florida and conformed to the NIH *Guide for Care and Use of Laboratory Animals*. Animals were acclimatized for at least 7 days before surgery with *ad libitum* access to water and standard chow, and fasted for 12 hours prior to anesthetic induction with continued water access.

### Cardiopulmonary Bypass Hardware and Consumables

Bypass Console: Sorin/Stöckert SCP centrifugal blood pump console (LivaNova PLC, London, UK) with an adult hollow-fiber membrane oxygenator, venous reservoir, integrated heat exchanger, and biocompatible perfusion tubing pack (Medtronic Inc., Minneapolis, MN).

Arterial Cannula: 20 Fr Fem-Flex II arterial cannula (Edwards Lifesciences, Irvine, CA).

Venous Cannulas: 20 Fr right-angle single-stage venous cannulas × 2 (DLP single staged venous cannulas, Medtronic, Minneapolis, MN).

Cardioplegia Setup: 12-gauge antegrade aortic root cardioplegia catheter with active pressure monitoring line and root vent.

Topical Cooling System: The Gaymar Medi-Therm III hypothermia system (Stryker/Gaymar, Portage, MI) was used for temperature control (Figure 1). Sterile epicardial topical cooling pad (Mul-T-Pad, Stryker/Gaymar, Portage, MI) positioned circumferentially within the pericardial cradle; fine-needle thermistors for transmural myocardial temperature logging.

**Figure 1.**
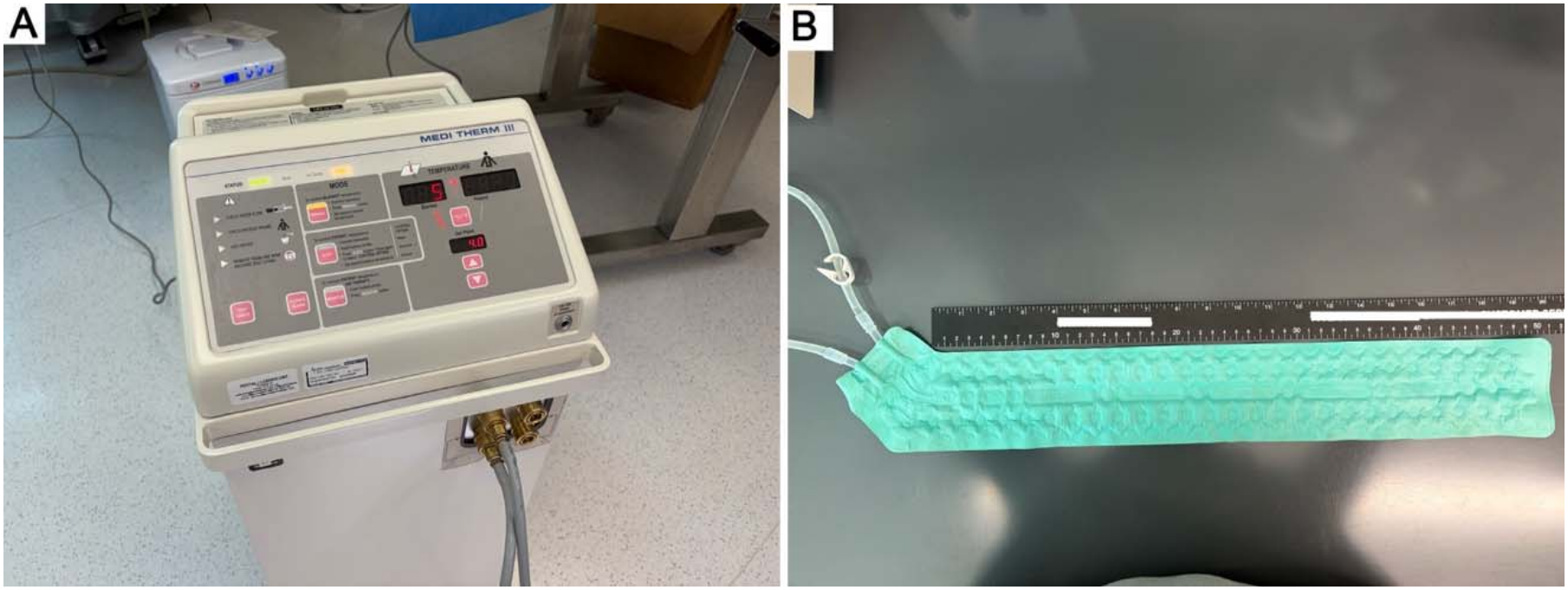
(A) The Gaymar Medi-Therm III hypothermia system (Stryker/Gaymar, Portage, MI), set to circulate water at 4 °C; (B) the cooling pad used in animals 2 and 3 (8 cm × 50 cm).

Suture Materials: 4-0 Prolene (polypropylene) on RB-1 needles for aortic and caval purse-string sutures; rubber Rummel tourniquet snuggers; #1 and 2-0 Silk stay sutures.

### Anesthesia and Perioperative Monitoring

Animals were premedicated with ketamine (20 mg/kg), atropine (0.04 mg/kg) and diazepam (2 mg/kg), followed by endotracheal intubation with a 7.5-8.5 mm endotracheal tube. Anesthesia was maintained with inhaled isoflurane (2-3%) delivered in 100% oxygen (FiO_2_ 1.0). An arterial line was placed percutaneously in the left common carotid artery for continuous blood pressure monitoring, and central venous access was secured via the right jugular vein. Electrocardiography (ECG), core body temperature, oxygen saturation and central venous pressure (CVP) were monitored continuously. Arterial blood gases (ABGs) were measured every hour. Activated coagulation time (ACT) was assessed serially to maintain values ≥ 400 seconds.

### Cardiopulmonary Bypass Initiation

A midline sternotomy was performed, the pericardium was incised and pericardial stay sutures were placed to create a stable surgical cradle. Systemic anticoagulation was achieved with a full dose of heparin (300 IU/kg). The ascending aorta was cannulated through a purse-string suture with a 20 Fr Fem-Flex II arterial cannula. The superior vena cava (SVC) and inferior vena cava (IVC) were individually encircled and cannulated through 4-0 Prolene purse-string sutures with 20 Fr right-angle single-stage venous cannulas (Edwards Lifesciences, Irvine, CA) connected to the bypass circuit.

Cardiopulmonary bypass was initiated with a centrifugal pump circuit primed with crystalloid solution, mannitol, heparin and sodium bicarbonate. Flow was adjusted to maintain a target cardiac index (CI) of 2.2–2.5 L/min/m^2^ and a mean arterial pressure (MAP) of 55 - 75 mmHg.

### In Situ Cardiac Circulatory Isolation and Topical Myocardial Cooling

The donor heart preservation phase was simulated without cardiectomy. Once full CPB support was established and stable, the caval snares were tightened around the SVC and IVC cannulas (total bypass), so that all systemic venous return drained to the circuit. An antegrade cardioplegia catheter was secured in the proximal ascending aorta and an aortic cross-clamp was applied. Cold del Nido cardioplegia (1 L per animal) was infused into the aortic root to achieve rapid and complete myocardial arrest. After cardioplegic arrest, the great vessels were left intact, with no cardiectomy or vascular transection, and myocardial hypothermia was sustained for a 2-hour preservation period. A sterile topical cooling pad was positioned around the heart within the pericardial cradle, providing continuous cooling without direct contact of ice with the epicardium (Figure 2). Cardiac decompression during total bypass and cardioplegic arrest was achieved by placing a left ventricular (LV) vent through the right superior pulmonary vein (RSPV) into the LV cavity alongside an aortic root vent catheter connected to active cardiotomy suction. Complete ventricular decompression was confirmed visually by sustained collapse of the right and left ventricles without distension throughout the 2-hour preservation period. Before the aortic cross-clamp was released, the heart was systematically de-aired by temporarily reducing venous return to allow cardiac filling, gently agitating the ventricles, placing the animal in a mild Trendelenburg position, ventilating the lungs and applying continuous aspiration through the aortic root vent until all visible air bubbles cleared.

**Figure 2.**
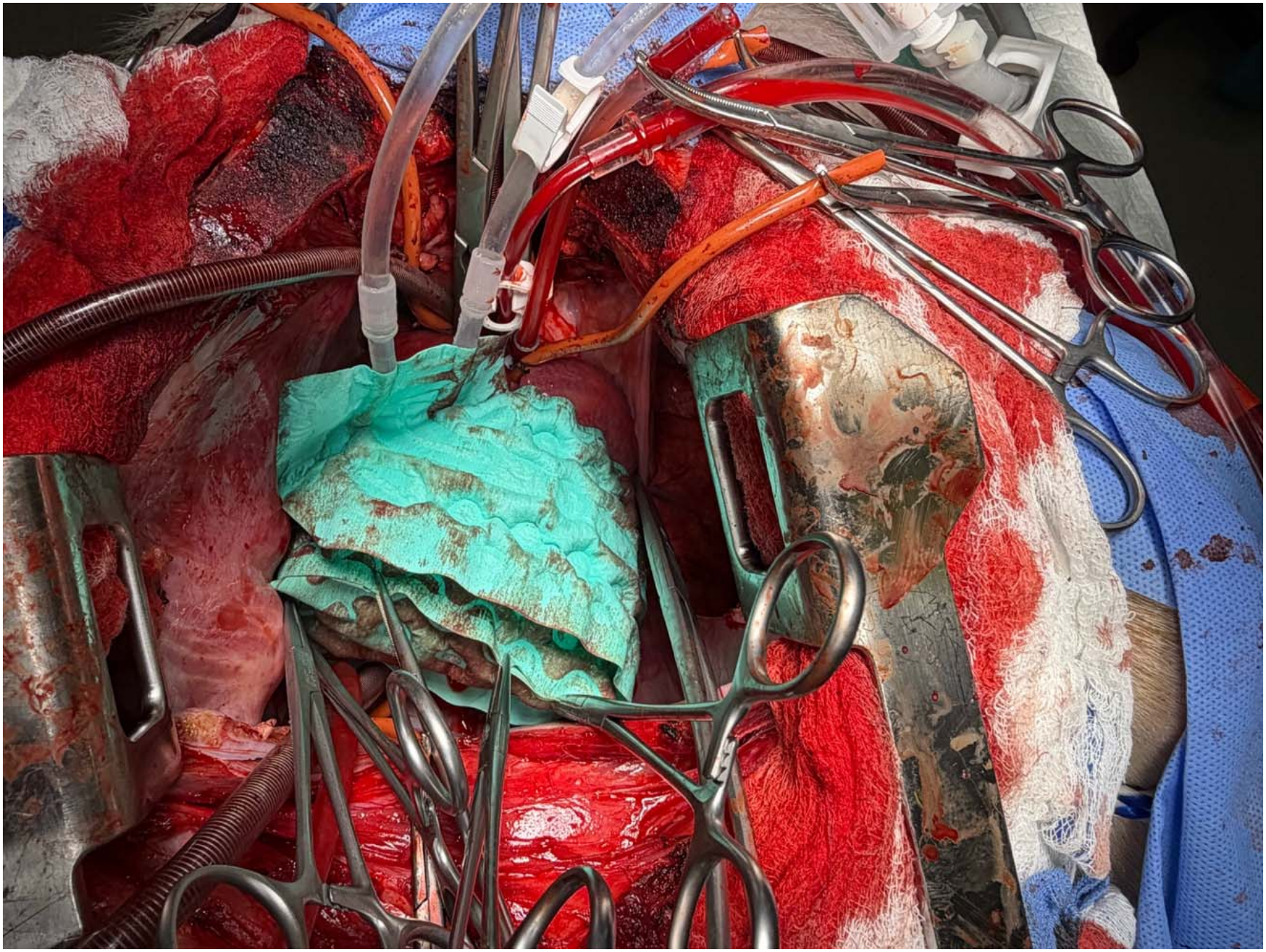
*In situ* heart preservation using sterile topical cooling pad/wrap under cardioplegic arrest.

### Reperfusion, Weaning, and Post-Procedure Observation

After the 2-hour simulated preservation period, the topical cooling pad was removed, the caval snares were released and the aortic cross-clamp was removed to restore native coronary perfusion. Ventricular fibrillation was treated with internal direct current defibrillation (30 joules). CPB was weaned and discontinued once hemodynamic stability was restored. During the 4-hour observation period, animals were maintained under continuous isoflurane anesthesia (2.5%-3%) with mechanical ventilation, ECG monitoring and invasive arterial and central venous pressure monitoring without further surgical intervention. Vasopressor support during the 4-hour observation consisted of a continuous phenylephrine infusion at 150 mL/h (0.04 mg/mL) to maintain the target MAP (55-75 mmHg).

### Biospecimen Collection and Downstream Processing

Blood and urine samples were collected at baseline, hourly during bypass and arrest and hourly through the 4-hour post-procedure observation for biochemical, electrolyte and biomarker profiling. At the 4-hour endpoint, animals were euthanized under deep anesthesia and tissue samples (heart, kidneys, lungs, liver, pancreas, spleen and brain) were harvested, flash-frozen in liquid nitrogen and preserved for multi-omics and histological analysis.

## Results

Three female Yorkshire swine (60 – 70 kg) were enrolled in the initial experimental cohort. Animal 1 underwent sternotomy, central cannulation, CPB initiation and 2 hours of cardioplegic arrest under the topical cooling pad. During weaning, the animal developed refractory low cardiac output and severe ventricular distension and could not be separated from CPB. This animal was excluded from post-CPB analyses. Technical debriefing identified inadequate initial left ventricular decompression and incomplete coronary air evacuation during early reperfusion. For the next two animals we changed to a smaller cooling pad (8 cm × 50 cm, as shown in Figure 1B), which could be wrapped around the heart more easily. Animals 2 and 3 were separated from CPB with restoration of sinus rhythm and completed the full 4-hour observation on the phenylephrine infusion described above.

As shown in Table 1, after separation from CPB, MAP was 70 ± 18 mmHg and heart rate was 89 ± 8 bpm on the phenylephrine infusion. Arterial pH fell from 7.49 (7.49-7.50) at baseline to 7.35 (7.34-7.36) at separation from CPB as PaCO_2_ rose from 43 (41-44) to 52 (49-56) mmHg. At 4 hours pH was 7.43 (7.37-7.48) and PaCO_2_ 45 (42-47) mmHg. Blood glucose rose from 79.5 mg/dL to 256 mg/dL at the onset of arrest and declined to 96 mg/dL by 4 hours. Hematocrit fell from 28.5% to 20.5% on CPB with crystalloid prime hemodilution and was 24.5% at separation from CPB and 20.5% at 4 hours. No blood was transfused.

**Table 1.** Hemodynamic and blood values in the two animals weaned from CPB (n = 2).

| **Parameter** | **Baseline** | **On CPB (onset of arrest)** | **After separation from CPB** | **4 hours after CPB** |
|---|---|---|---|---|
| **Heart Rate (bpm)** | 76 ± 13 | Arrested (0) | 89 ± 8 | 88 ± 7 |
| **Mean Arterial Pressure (mmHg)** | 77 ± 13 | 55-75 (pump target) | 70 ± 18 | 68 ± 15 |
| **Arterial pH** | 7.49 (7.49-7.50) | 7.37 (7.37-7.38) | 7.35 (7.34-7.36) | 7.43 (7.37-7.48) |
| **PaCO_2 (mmHg)** | 43 (41-44) | 53 (51-54) | 52 (49-56) | 45 (42-47) |
| **Base Excess (mmol/L)** | 10 (9-11) | 5.5 (5-6) | 3 (0-6) | 5 (2-8) |
| **Blood Glucose (mg/dL)** | 79.5 (67-92) | 256 (241-271) | 199.5 (159-240) | 96 (77-115) |
| **Hematocrit (%)** | 28.5% (26-31%) | 20.5% (17-24%) | 24.5% (23-26%) | 20.5% (18-23%) |

Values for HR and MAP are mean ± SD (n = 3 baseline, n = 2 post-CPB); ABG, glucose and hematocrit values are mean (range) of the two weaned animals. Blood values on CPB are from the sample taken at the onset of arrest. Those after separation are from the first sample after CPB.

## DISCUSSION

This study describes a simplified *in situ* porcine surgical model simulating heart transplantation that avoids the technical morbidity of cardiectomy while reproducing the principal operative stresses of the recipient operation. Our group’s prior experience with full orthotopic cardiac auto-transplantation highlighted major anatomical obstacles inherent to swine^2^. Because swine have relatively short great vessels, transecting the aorta, pulmonary artery and venae cavae leaves minimal cuff length, which makes tension-free primary re-anastomosis technically challenging. In this *in situ* model, leaving the great vessels intact avoids anastomotic stenosis, bleeding and kinking, so that end-organ changes can be attributed to CPB, cardioplegic arrest and reperfusion and not to vascular reconstruction.

Topical hypothermia is widely used during prolonged cardioplegic arrest. Ice slush can cause phrenic nerve paresis, which has also been reported, at a lower rate, with cooling jackets^19^. The sterile topical cooling pad used in our protocol circulates cold water through a compliant, smooth barrier and avoids direct contact of ice with the epicardium and surrounding tissues.

By combining hourly biofluid sampling with terminal harvest of seven organs, this model provides a resource for mechanistic studies and cross-species comparison. It can be used to test whether cardiac ischemia-reperfusion and CPB trigger remote organ injury, for example acute lung injury through circulating mitochondrial DAMPs, as we recently reported after renal ischemia-reperfusion in mice^20^. The *in situ* model allows investigators to examine whether cardiac arrest and reperfusion cause pulmonary microvascular barrier breakdown and alveolar-capillary leakage independently of allograft rejection.

This model may also help define early signatures of cardiac surgery-associated acute kidney injury (CSA-AKI), including acute tubular stress (e.g., NGAL, KIM-1, loss of brush border integrity and apoptotic transcriptional programs) induced by non-pulsatile CPB perfusion and systemic inflammation. It also allows liver, pancreas, spleen and brain tissue to be examined for metabolic, microvascular and neuroinflammatory responses to cardiac surgery. Our group has argued for combining large-animal models with rodent and human organoid systems to identify conserved mechanisms of remote organ damage^21^. Snap-frozen tissue from seven organs collected under controlled surgical conditions provides material for such cross-species analyses.

### Limitations

This report has several limitations. It describes three animals, one of which could not be separated from CPB, so all post-CPB data come from two animals and the reproducibility of the model remains to be established. Observation ended 4 hours after weaning from CPB, without recovery from anesthesia. Our next step is to extend observation beyond 24 hours with dedicated post-operative intensive care. We report hemodynamic and blood gas data only. Cardiac function, myocardial injury markers and remote organ injury readouts are not reported here. Hemodynamics after CPB were supported by a continuous phenylephrine infusion, which may confound renal and splanchnic readouts. Because the heart is neither excised nor reimplanted, the model does not reproduce donor brain death, procurement, *ex situ* storage, cardiac denervation or implantation ischemia. Immune responses are excluded, which allows researchers to isolate non-immune surgical and preservation variables such as CPB, ischemia and ischemia-reperfusion injury. All animals were young, healthy females.

## Conclusion

We describe the protocol and our initial experience with an *in situ* porcine simulation of the recipient operation without cardiectomy. By reproducing central CPB, caval snaring, cold cardioplegic arrest, 2 hours of preservation under a topical cooling pad and reperfusion with weaning from bypass, this model isolates the procedural insult from donor variability and alloimmune factors. With further validation, this platform can be used to investigate organ preservation and heart transplantation-induced remote organ injury, to test novel organ preservation devices and to identify therapeutic targets for multi-organ protection.

## ACKNOWLEDGMENTS

This work was supported, in part, by the National Institute of Diabetes and Digestive and Kidney Disease of the National Institutes of Health under award numbers R01DK138092, R01DK134000, and R01DK134028.

The content is solely the responsibility of the authors and does not necessarily represent the official views of the National Institutes of Health.

## AUTHOR CONTRIBUTIONS

Z.T., R.L. and L.L. conceived and designed the study presented in the manuscript. M.A., N.M., and L.L. performed the porcine surgical procedures, cannulations, and cardiopulmonary bypass operations. Z.T., D.R.C., N.H., K.W., G.A., N.H.S., R.N., N.N.Z., Y.T., and L.W. assisted with perioperative monitoring, anesthesia maintenance, biofluid collections, and organ tissue harvesting. Z.T. and D.R.C. analyzed the hemodynamic, blood gas, and physiological data. Z.T. wrote the original manuscript draft. M.A., N.M., D.R.C., L.W., R.L., and L.L. critically reviewed, edited, and approved the final manuscript. All authors read and approved the manuscript for submission.

